# Mechanistic Role of GLP-1RA in Suppressing Adenine-Induced Fibrotic Signaling independent of Weight Loss

**DOI:** 10.64898/2026.12.10.773059

**Authors:** Falguni Das, Subrata Debnath, Kumar Sharma, Swetha Kanduri

## Abstract

Chronic kidney disease (CKD), a major complication of type 2 diabetes mellitus (T2DM) is largely driven by tubular injury and progressive interstitial fibrosis. Recent studies have demonstrated that glucagon-like peptide-1 receptor agonists (GLP-1RAs) confer significant renoprotective effects in patients with T2DM and CKD. However, the signaling mechanisms by which GLP-1RAs activation inhibits tubular injury other than weight loss effect in diabetic kidney disease (DKD) have remained poorly understood. In the present study, we identifed a novel mechanism of GLP-1RAs mediated renoprotection by attenuating adenine induced fibrotic protein expression and tubular hypertrophy.

In an *in vitro* model, human proximal tubular epithelial (HK-2) cells were treated with 20 µM adenine to induce protein kinase B (Akt)**–**tuberous sclerosis complex 2 (tuberin) phosphorylation and subsequent activation of the mammalian target of rapamycin complex 1 (mTORC1). Further, we performed immunoblotting, immunoprecipitation and transfection with constitutively active PI3K,Akt, and mTORC1 constructs to assess the effects of the GLP-1RAs, semaglutide on phosphoinositide 3-kinase (PI3K)**-**Akt mTORC1 signaling, extracellular matrix protein expression (fibronectin and collagen Iα2) and cellular hypertrophy. Reportedly, cellular hypertrophy was quantified by calculating the protein-to-cell ratio.

Adenine robustly increased Akt phosphorylation, inactivating tuberin and activating mTORC1 by enhanced phosphorylation of S6 kinase and 4EBP-1. Semaglutide significantly inhibited adenine-induced Akt and tuberin phosphorylation and suppressed mTORC1 activation. Functionally, adenine promoted tubular hypertrophy and increased fibronectin and collagen-Iα2 expression, whereas GLP-1RA markedly reduced these responses. Constitutively active PI3K-Akt-mTORC1 mimicked adenine’s profibrotic effects and abolished the inhibitory actions of GLP-1RA, indicating that GLP-1RA acts upstream of PI3K to block activation of the PI3K/Akt/mTORC1 pathway.

GLP-1RA suppresses adenine-activated PI3K-Akt-mTORC1 signaling to attenuate tubular hypertrophy and extracellular matrix accumulation. These findings identify a previously unrecognized mechanism underlying the renoprotective actions of GLP-1RAs and highlight their therapeutic potential for mitigating early fibrotic processes in diabetic kidney disease.

## Introduction

Chronic kidney disease (CKD) represents a major public health challenge, driven by the increasing prevalence of diabetes mellitus, hypertension, obesity, and metabolic syndrome, while effective therapeutic options remain limited^1^. More than 37 million individuals in the United States are affected by CKD, which is associated with an elevated risk of cardiovascular disease and progressive loss of kidney function, ultimately leading to end-stage kidney disease ^2^. Conversely, CKD also serves as a risk multiplier in patients with diabetes and hypertension^3^. Therefore, a deeper understanding of the mechanisms underlying CKD progression is critical for the development of novel and effective therapeutic strategies.

Adenine is a purine nucleoside that also functions as an extracellular signaling molecule by engaging receptors that are widely expressed across multiple organs^4^. Recent studies indicate that elevated adenine levels can directly contribute to kidney injury by promoting glomerulosclerosis, tubular atrophy, and interstitial fibrosis^5^. Moreover, endogenous adenine has recently been recognized as an important contributor to chronic kidney disease, including diabetic kidney disease, and in adenine-induced CKD mouse models, which are commonly used to recapitulate key features of human CKD^6,7^

Glucagon-like peptide-1 (GLP-1) is a peptide hormone that has garnered substantial attention in recent years^8^. Its receptor, a member of the G protein coupled receptor (GPCR) family, is widely expressed on the surface of diverse human cell types^9,10^. GLP-1 receptor agonists (GLP-1RAs) have emerged as effective and well-established therapies for diabetes mellitus^11^. However, the precise mechanisms by which GLP-1RAs confer renoprotection remain incompletely understood ^12^. In particular, the signaling pathways mediating adenine induced profibrotic protein expression and the potential role of GLP-1RAs in modulating these pathways have not been explored. In the present study, we investigate a previously unrecognized mechanism of GLP-1RA mediated renoprotection and examine their effects on adenine induced fibrotic protein expression and tubular hypertrophy.

## Materials and Methods

### Cell culture

Human proximal tubular epithelial (HK-2) cells were obtained from the American type culture collection (ATCC) and maintained in DMEM/F12 medium supplemented with 10% fetal bovine serum, as previously described.^13^ For experimental treatments, cells were plated and once confluent, subjected to serum deprivation for 24 hours prior to exposure to 20 µM adenine for the indicated durations. In selected experiments, serum-starved cells were pretreated with rapamycin or GLP-1RA for 1 hour before adenine administration.

### Materials

Tissue culture materials and Opti-MEM medium were purchased from Thermo Fisher Scientific. Adenine, protease inhibitor cocktail, phenylmethylsulfonyl fluoride (PMSF), NP-40, sodium orthovanadate (Na_3_VO_4_), β-actin, fibronectin antibodies and semaglutide (GLP-1 receptor agonist) were obtained from Sigma-Aldrich. Antibodies against phosphor S6 kinase (Thr389), phosphor 4E-BP1 (Thr37/46), phospho-Akt (Ser473), phospho-tuberin (Thr1462), S6 kinase, 4E-BP1, and Akt were purchased from Cell Signaling Technology. Antibodies against actin and collagen I (α2) were purchased from Santa Cruz Biotechnology (Dallas, TX). Anti-HA antibody was purchased from Covance (Princeton, NJ). Rapamycin and the pan-Akt kinase inhibitor MK-2206 were obtained from Selleck Chemicals and Calbiochem, respectively. Polyvinylidene difluoride (PVDF) membranes were obtained from PerkinElmer. The transfection reagent FuGENE HD was purchased from Promega (Madison, WI).

The constitutively active mTOR expression vector (SL1I2017T) was kindly provided by Dr. Tatsuya Maeda (Institute of Molecular Biology, The University of Tokyo, Japan). This mutant contains four amino acid substitutions (I2017T, V2198A, L2216H, and L2260P) and is hereafter referred to as constitutively active mTOR (CA-mTOR).^14^ Constitutively active HA-Myr-Akt (pCMV6-Myr-Akt-HA) expression vectors were generously provided by Dr. Thomas Franke (Harvard University).^15^ The HA-tagged wild-type p85 regulatory subunit of phosphoinositide 3-kinase (PI3K) was a gift from Dr.

Wataru Ogawa (Kobe University, Japan).^16^ Kinase-dead mTOR (mTOR-KD) constructs were obtained from Addgene.^17^

### Cell Lysis

Cells were lysed on ice for 30 minutes in ice-cold RIPA buffer containing 20 mM Tris-HCl (pH 7.5), 150 mM NaCl, 1% NP-40, 5 mM EDTA, 1 mM PMSF, and 0.1% protease inhibitor cocktail. Lysates were centrifuged at 10,000 × g for 30 minutes at 4 °C, and the clarified supernatants were collected for protein quantification.

### Immunoblotting

Equal amounts of protein were resolved by SDS–polyacrylamide gel electrophoresis and transferred onto PVDF membranes. Membranes were incubated overnight at 4 °C with the indicated primary antibodies (1:1,000). After washing, membranes were incubated with horseradish peroxidase–conjugated secondary antibodies (1:10,000). Protein bands were visualized using enhanced chemiluminescence (ECL) and detected by exposure to X-ray film.^18^

### Measurement of Cell Hypertrophy

To assess cell hypertrophy, treated cell monolayers were trypsinized and collected. Cell numbers were determined using a hemocytometer. Cells were then lysed and total protein content was measured. Hypertrophy was expressed as the ratio of total protein content to cell number.^19^

### Transfection

Proximal tubular epithelial cells were transiently transfected with 500 ng of either empty vector or the indicated expression plasmids. PBS-washed cell monolayers were incubated in Opti-MEM medium. Plasmid DNA or vector was mixed with FuGENE HD in Opti-MEM and allowed to form complexes for 5 minutes before addition to the cells. Cells were incubated at 37 °C in a humidified incubator for 6 hours, after which complete medium was added. Cells were cultured for an additional 24 hours prior to serum starvation, as described previously.^19^

### Statistical Analysis

Data are expressed as mean ± SD. Statistical significance was determined using analysis of variance (ANOVA) in GraphPad Prism (Boston, MA, USA). A *P* value < 0.05 was considered statistically significant.

## Results

### Adenine stimulates mTOR activity

Akt-mediated phosphorylation-dependent inactivation of tuberin is known to enhance mTORC1 activity^20^,^21^. To determine whether adenine modulates this pathway, we first examined the phosphorylation status of tuberin, a downstream target of Akt and an upstream regulator of mTOR^22^, following adenine exposure. Adenine treatment markedly increased tuberin phosphorylation in a time-dependent manner from 15 minutes to 1 hour, following the same time course as Akt phosphorylation (Fig. 1A, and 1B). Because phosphorylation of both Akt and tuberin promotes mTORC1 activation, we next assessed mTORC1 activity by measuring the phosphorylation of its endogenous substrates, 4EBP-1 and S6 kinase^23^. Consistent with enhanced pathway activation, adenine significantly increased the phosphorylation of both 4EBP-1 and S6 kinase (Fig. 1C and 1D) .Together, these results demonstrate that adenine stimulates mTORC1 signaling through Akt-dependent phosphorylation of tuberin. Figures 1E, 1F, 1G, and 1H present the statistical analyses corresponding to Figures 1A, 1B, 1C, and 1D, respectively.

**Figure 1.**
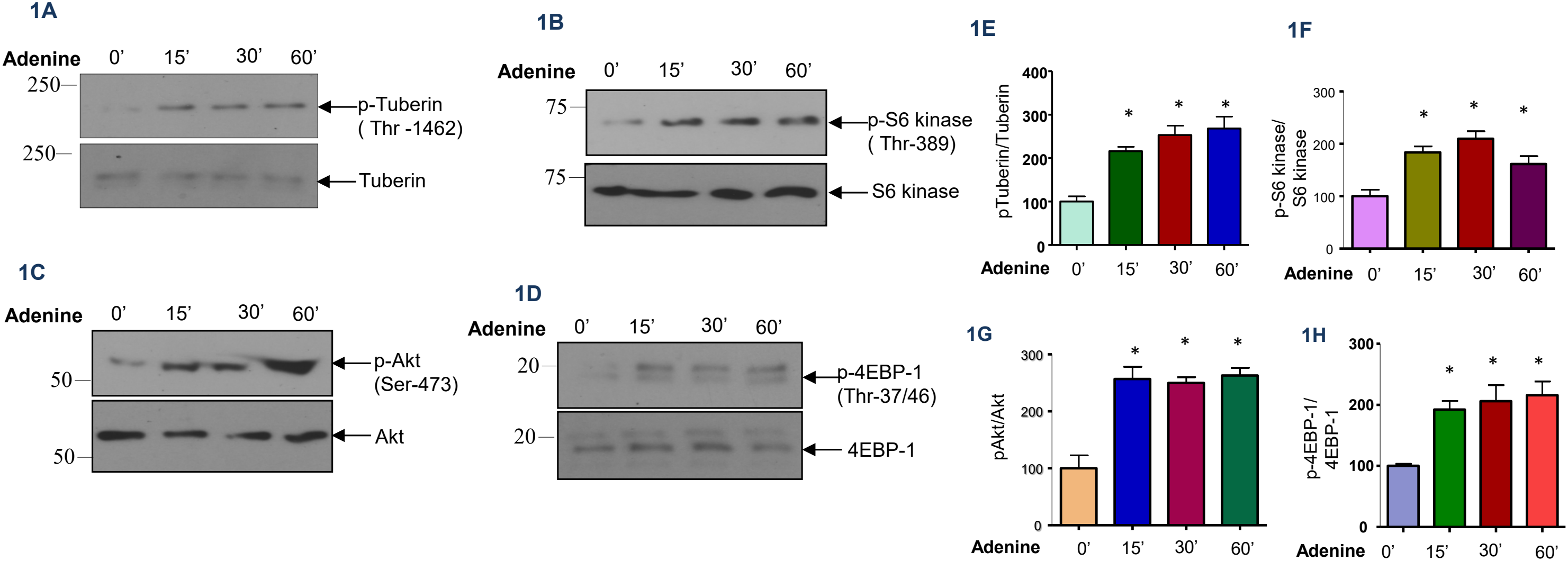
Adenine inactivates Tuberin to enhance mTORC1 Signaling: Serum-starved human proximal tubular epithelial cells (HK-2) were incubated with 20 µM of Adenine for indicated periods of time. Representative blots from three independent experiments are shown (A, B, C and D). Quantification and statistical significance of these data are shown in the figures E, F, G and H. Data are expressed from *n* = 3 independent experiments; \**p* < 0.01–0.001 compared with 0 min.

### mTOR Is Essential for Adenine-Driven Downstream Phosphorylation Events

Having established that adenine stimulates mTOR signaling, we next evaluated the functional involvement of mTOR using rapamycin. Treatment of HK-2 cells with rapamycin effectively inhibited adenine-induced phosphorylation of S6 kinase and 4EBP-1. In this experiment, cells were pretreated with rapamycin for 1 hour, followed by incubation with adenine for 30 minutes (Fig. 2A and 2C). To further validate these findings, we utilized a kinase-dead, dominant-negative form of mTOR. Expression of dominant-negative mTOR markedly suppressed adenine-stimulated phosphorylation of S6 kinase, confirming successful inhibition of endogenous mTOR activity (Fig. 2B).Consistent with these observations, dominant-negative mTOR also prevented adenine-induced phosphorylation of 4EBP-1 (Fig. 2D). In Figures 2B and 2D, cells were transfected with a Myc-tagged dominant-negative (DN) mTOR construct or a control vector for 24 hours, followed by incubation with adenine for 30 minutes.Figures 2E, 2F, 2G, and 2H present the statistical analyses corresponding to Figures 2A, 2B, 2C, and 2D, respectively.

**Figure 2.**
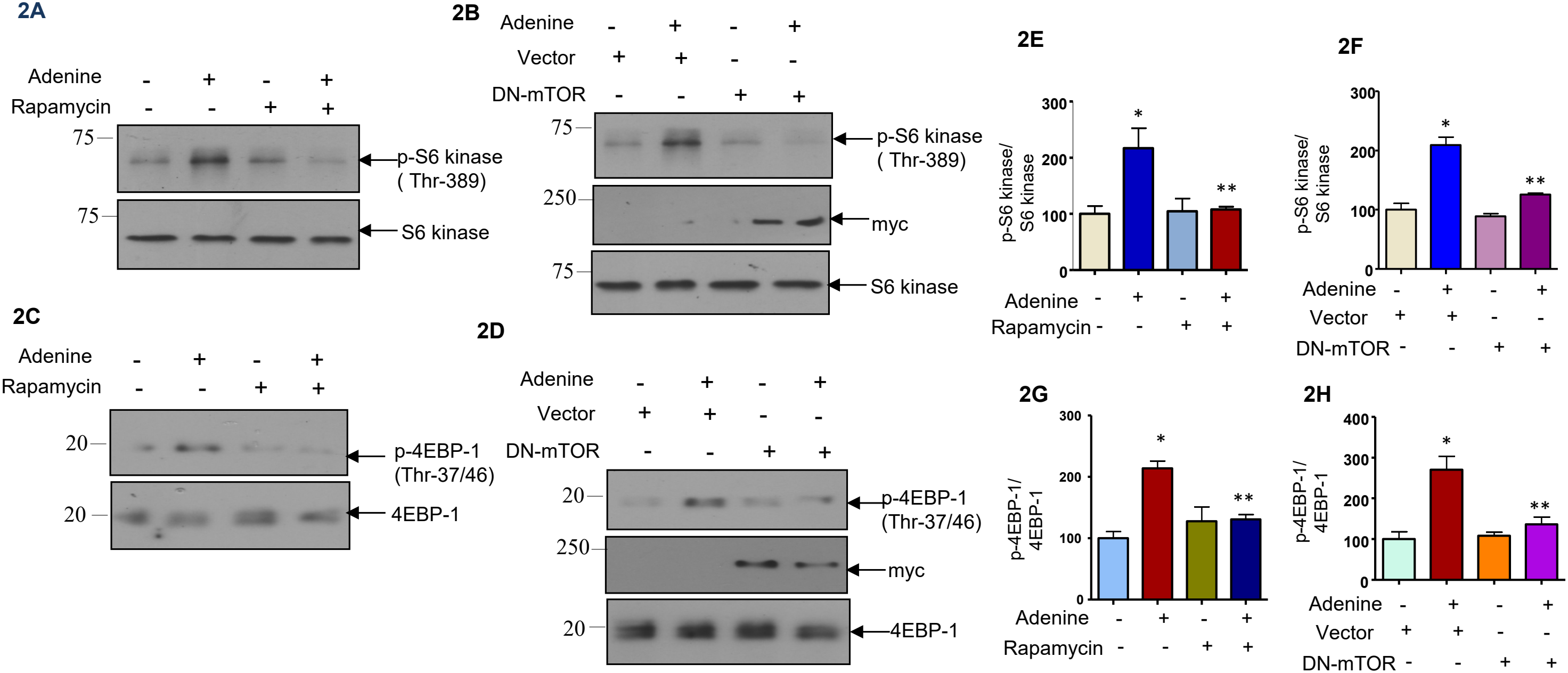
Rapamycin and Mutant mTOR Suppress Adenine-Induced mTORC1 Activation: Quiescent HK-2 cells were pretreated with 25 nM Rapamycin (A, C) for 1 hour or transfected with myc tagged dominant-negative (DN) mTOR (B, D) for 24 hours prior to stimulation with 20 µM adenine for 30 minutes. Cell lysates were immunoblotted with indicated antibodies. Representative blots from three independent experiments are shown. The Panels of each blot (E,F G and H) show quantification of protein expression with mean ± SE of 3 experiments. In panel E *p < 0.05 vs Control; **p < 0.001 vs Adenine. In panels F –H, *p < 0.01 vs control **p < 0.001 vs Adenine alone.

Together, these results demonstrate that both pharmacological and genetic inhibition of mTOR effectively suppress adenine-stimulated activation of mTORC1 targets. These findings, combined with the results described above, conclusively show that adenine increases mTOR activity, leading to phosphorylation of S6 kinase and the translational repressor 4EBP-1.

### Semaglutide Inhibits Adenine-Driven Activation of Akt–Tuberin and mTORC1 Pathways

Treatment of HK-2 cells with semaglutide markedly inhibited adenine-induced phosphorylation of Akt and tuberin (Fig. 3A and 3B). Here Serum starved HK-2 cells were treated with GLP-1R agonists (Semaglutide) for 1 h prior to incubation with Adenine for 30 minutes Likewise, semaglutide suppressed adenine-stimulated activation of mTORC1 (Fig. 3C). Here, serum-starved cells were treated with the GLP-1R agonist semaglutide for 1 hour prior to incubation with adenine for 30 minutes. Figures 3D, 3E, and 3F show the quantitative statistical analyses of the data presented in Figures 3A, 3B, and 3C, respectively. Taken together, these findings indicate that GLP-1RA attenuates Akt-dependent mTORC1 activation.

**Figure 3.**
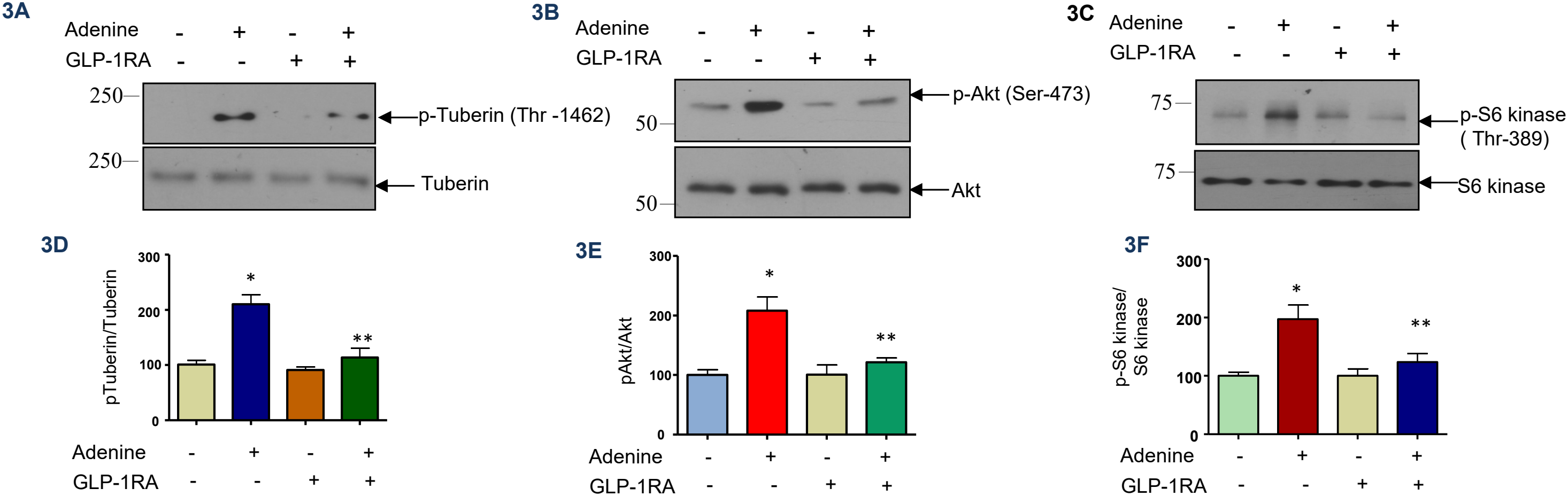
GLP-1RA Suppresses Adenine-Induced Akt/Tuberin Phosphorylation and mTORC1 Activation: Serum starved HK-2 cells were treated 5µm of GLP-1RA (Semaglutide) for 1 h prior to incubation with Adenine (20 µm) for 30 minutes. Cell lysates were immunoblotted with indicated antibodies. Representative blots from three independent experiments are shown (A, B and C). *Bottom panels (D-* F) show quantification of the blots. Mean ± S.E. of three experiments is shown. *, *p* < 0.01 *vs* control; **, *p* < 0.01 between adenine and adenine plus GLP-1RA.

### Attenuation of Adenine-Mediated Cellular hypertrophy and Fibrotic Marker Expression by GLP-1RA

We previously demonstrated that adenine is detectable at low levels within normal glomeruli and renal vasculature in healthy kidneys, but is markedly increased in regions of arteriolosclerosis, tubulointerstitial fibrosis, and early glomerulosclerosis in diabetic kidneys^6^. To further explore this finding, we investigated the role of adenine in human proximal tubular hypertrophy, as assessed by the ratio of total protein to cell number. Adenine markedly increased cellular hypertrophy (Fig. 4A, **lane 2**). Notably, semaglutide effectively blocks adenine-induced hypertrophy in proximal tubular epithelial cells (Fig. 4A, **lane 3 and 4**). In this experiment, serum-starved cells were pretreated with the GLP-1R agonist semaglutide for 1 hour, followed by incubation with adenine for 24 hours. Hypertrophy was assessed by calculating the protein-to-cell number ratio.

**Figure 4.**
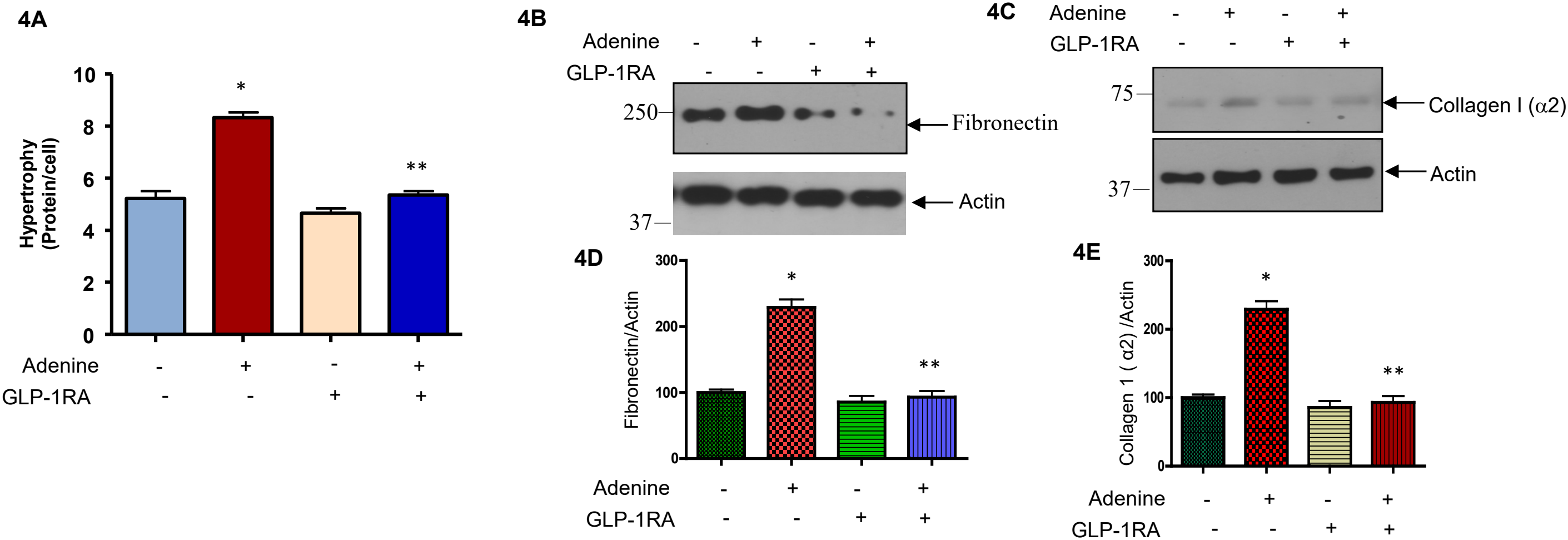
GLP-1RA reduces Adenine-Induced tubular cell hypertrophy and ECM protein expression: Serum starved HK-2 cells were pretreated with 5 µM GLP-1RA for 1 hour before stimulation with 20 µM adenine for 24 hours (A) or 30 minutes (B, C). Cellular hypertrophy was determined as described in the Experimental procedures (A). Cell lysates were analyzed by immunoblotting with the indicated antibodies (B and C). Quantifications are shown at the *bottom* (D & E). Mean ± S.E. of three experiments is shown. *, *p* < 0.01–*vs* Control; \*\**p* < 0.001 vs Adenine alone.

Similar to its effect on hypertrophy in proximal tubular epithelial cells, adenine significantly increased the expression of extracellular matrix proteins, including fibronectin and collagen I (α2) (Fig. 4B and 4C, **lane 2**). Furthermore, our results demonstrate that semaglutide significantly inhibited adenine-induced expression of fibronectin and collagen I (α2) (Fig. 4B and 4C, comparing **lane 2 with lane 4**). Here, the experimental conditions were the same as those described in Figure 3.These findings suggest that adenine activates mTORC1 signaling, which in turn promotes proximal tubular epithelial cell hypertrophy and extracellular matrix (ECM) protein accumulation. Notably, semaglutide effectively suppressed adenine-induced Akt–tuberin phosphorylation, mTORC1 activation, cellular hypertrophy, and ECM protein expression. Figures 4D and 4E show the quantitative analyses corresponding to Figures 4B and 4C, respectively.

### Constitutively Active PI3K–Akt–mTORC1 abolishes GLP-1RA’s Anti-Fibrotic and Anti-Hypertrophic Actions

To determine whether GLP-1RA acts upstream of PI3K in suppressing Akt-mediated extracellular matrix (ECM) protein expression, we co-transfected cells with constitutively active (CA) forms of PI3K (Myr-p110), Akt (Myr-Akt), and mTORC1 (CA-mTORC1), followed by adenine and GLP-1RA treatment. We then examined the expression of fibronectin and collagen I (α2) as indicators of matrix expansion. GLP-1RA markedly reduced adenine-induced fibronectin and collagen I (α2) expression (Fig. 5A-C, **lane 3**). Moreover, overexpression of CA-PI3K, CA-Akt, and CA-mTORC1 mimicked adenine’s effects and reversed the inhibitory actions of GLP-1RA on fibronectin and collagen I (α2) expression (Fig. 5A-C, **lane 4 vs. lane 3**). In this experiment, serum-starved proximal tubular cells were treated with the GLP-1R agonist semaglutide for 1 hour, followed by transfection with CA-PI3K (Fig. 5A), CA-Akt (Fig. 5B), or CA-mTORC1 (Fig. 5C) for 24 hours, and then incubated with adenine for 30 minutes. Figures 5D and 5E present the statistical analyses of fibronectin and collagen I (α2) corresponding to Fig. 5A. Similarly, Figures 5F and 5G correspond to Fig. 5B, and Figures 5H and 5I correspond to Fig. 5C.

**Figure 5.**
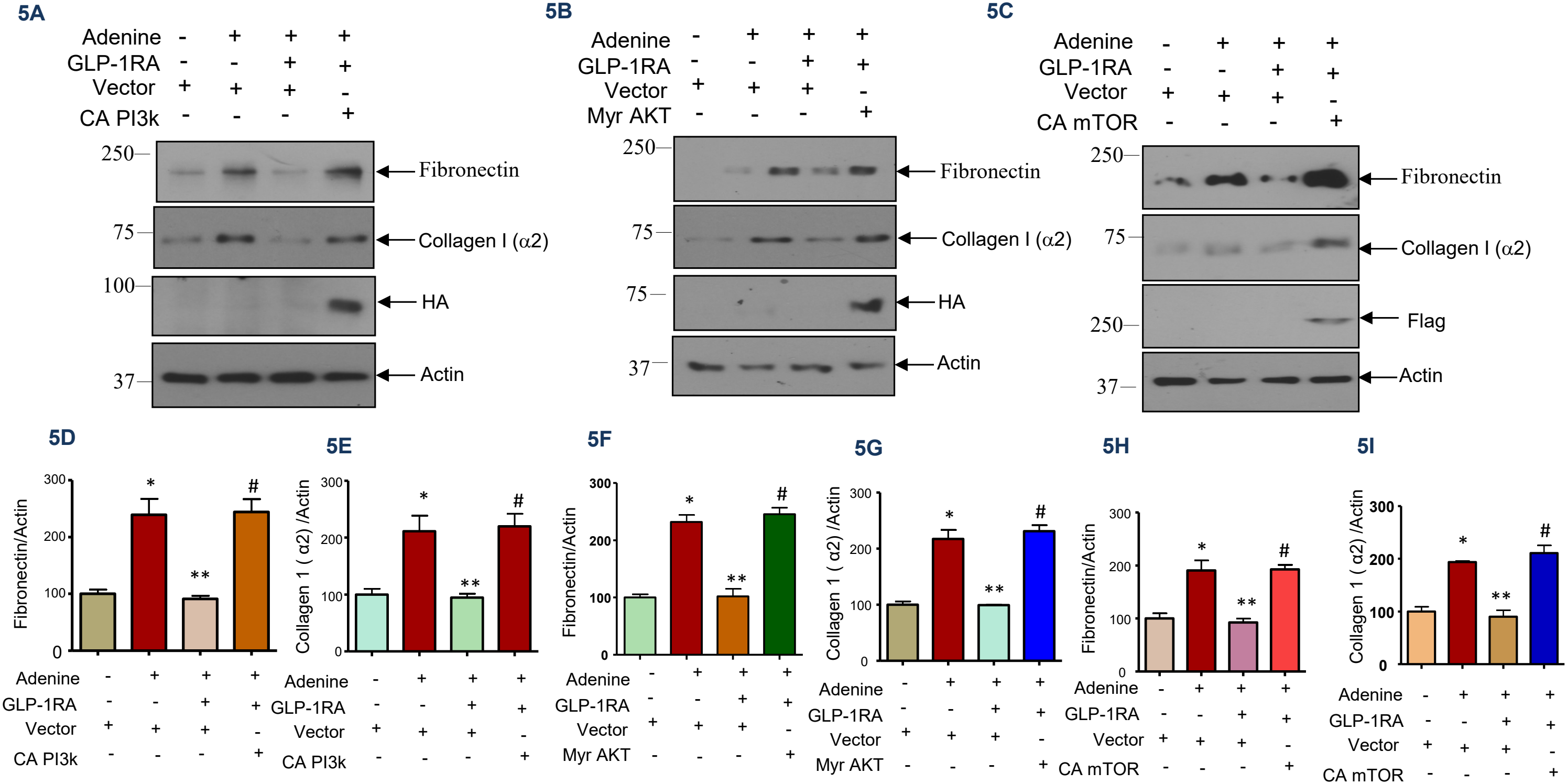
Constitutive Activation of PI3K/Akt/mTORC1 Signaling Abrogates GLP-1RA Induced Suppression of ECM Protein expression: HK-2 cells were transiently transfected with vector or plasmids encoding HA-tagged constitutively active PI3K (A), HA-tagged constitutively active Akt (B), or FLAG-tagged constitutively active mTORC1 (C). 24 hours after transfection, cells were treated with a GLP-1 RA (5 µM) for 1 h, followed by incubation with adenine (20 µM) for 24 h. Cell lysates were analyzed by immunoblotting using the indicated antibodies. Representative immunoblots from three independent experiments are shown (A–C). Densitometric quantification and statistical analysis are presented in the lower panels For A (D,E) :B (F,G) : C (H–I). *p < 0.01 vs. control; **p < 0.001 vs. adenine alone; # p < 0.01 comparison between lane 3 and lane 4.

Subsequently, we examined cellular hypertrophy using the same experimental design. Serum-starved cells were treated with the GLP-1R agonist semaglutide for 1 hour, followed by transfection with CA-PI3K (Fig. 6A), CA-Akt (Fig. 6B), or CA-mTORC1 (Fig. 6C), and then incubated with adenine for 24 hours. We observed a similar pattern, where CA-PI3K, CA-Akt, and CA-mTORC1 counteracted the inhibitory effects of GLP-1RA (Fig. 6A–6C).

**Figure 6.**
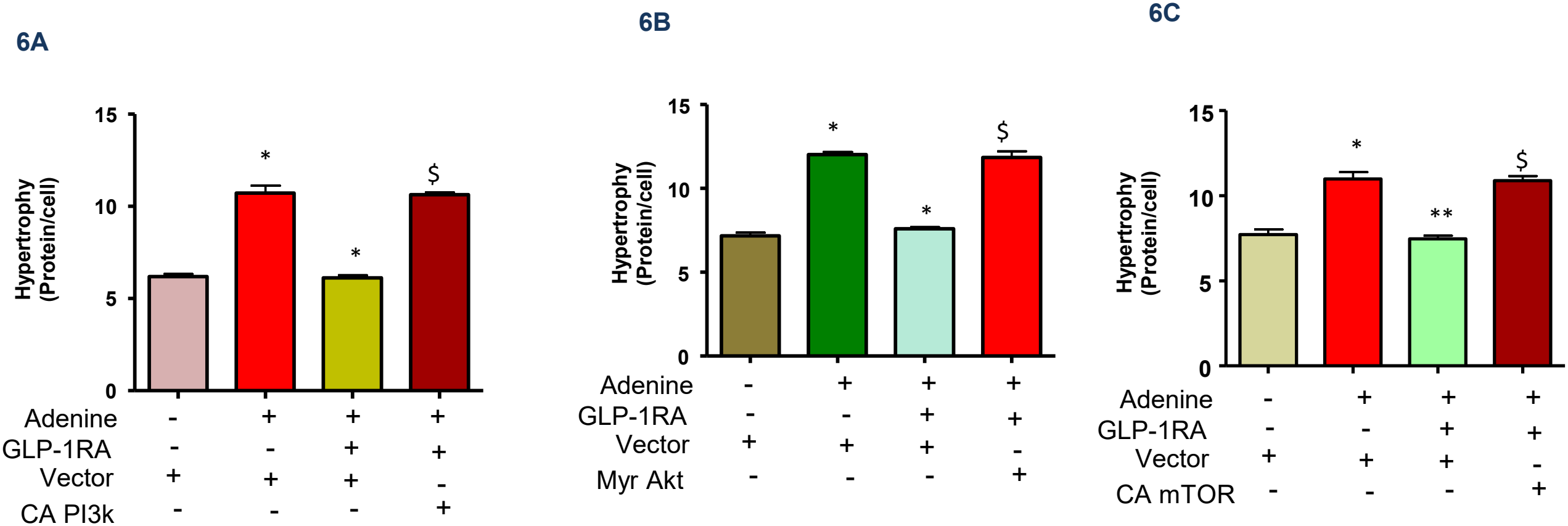
GLP-1RA Inhibition of Hypertrophy Is Blocked by Activated PI3K/Akt/mTORC1. HK-2 cells were transfected with an empty vector or expression constructs encoding HA-tagged constitutively active PI3K (A), HA-tagged constitutively active Akt (B), or FLAG-tagged constitutively active mTORC1 (C). After 24 h, cells were pretreated with a GLP-1RA (5 µM) for 1 h and subsequently exposed to adenine (20 µM) for an additional 24 h. Cellular hypertrophy was assessed by the total protein-to-cell ratio. Means ± SE of triplicate measurements are shown. *p < 0.01 relative to control; **p < 0.01 relative to adenine alone; $p < 0.01 represents the comparison between lane 3 and lane 4.

## Discussion

Our results identify a previously unrecognized mechanism by which GLP-1RAs attenuate adenine-induced signaling in HK-2 cells. This study highlights the role of GLP-1RAs in reducing tubular cell hypertrophy and extracellular matrix (ECM) accumulation, the two key pathological hallmarks of diabetic kidney disease. These findings provide novel insights into the molecular mechanisms underlying the renoprotective effects of GLP-1RAs. Moreover, our results offer mechanistic insight at the cellular signaling level, consistent with prior preclinical studies demonstrating the beneficial effects of GLP-1RAs in reducing tubular injury and interstitial alterations in diabetic models^24^. These protective effects are primarily mediated through suppression of ECM production via inhibition of the Wnt/β-catenin and TGF-β/Smad signaling pathways^25,26^ and are consistent with the renoprotective effects observed in adenine-induced chronic kidney disease models^27^.

Accumulating evidence suggests that GLP-1RAs exert renoprotective effects beyond glycemic control, including reduction in inflammation, oxidative stress, and fibrosis^28^,^29^. However, the signaling mechanisms by which GLP-1R activation attenuates tubular injury in diabetic kidney disease (DKD) remain incompletely understood.

Akt-mediated, phosphorylation-dependent inactivation of tuberin is a well-established mechanism that relieves inhibition of mTORC1 and thereby enhances downstream signaling^30,31^. Consistent with this paradigm, adenine exposure markedly increased tuberin phosphorylation in a time-dependent manner, paralleling the temporal pattern of Akt activation. Because tuberin serves as a critical upstream regulator of mTOR^32^, these findings suggest that adenine activates canonical Akt signaling leading to suppression of tuberin activity. This interpretation is further supported by the observation that adenine robustly increased phosphorylation of the mTORC1 substrates 4EBP-1 and S6 kinase, well-established markers of mTORC1 activation^13^.

In diabetic kidney disease renal hypertrophy is an early pathological feature characterized by increased protein content in tubular and glomerular cells^33^. ECM proteins progressively accumulate in the kidney, leading to disruption of tissue architecture, progressive renal dysfunction, and ultimately organ failure^34^. Beyond its established role in tumorigenesis, mTOR plays a critical role in the progression of DKD, including the development of renal fibrosis^35^. We have previously demonstrated that activation of the mTOR complex promotes proximal tubular epithelial cell hypertrophy, which precedes ECM accumulation and fibrotic remodeling.^19^ Here, we demonstrate that adenine induces tubular hypertrophy and upregulates ECM proteins, including fibronectin and collagen I (α2), indicating activation of pro-fibrotic signaling pathways.

We demonstrated that, in proximal tubular epithelial cells, adenine-driven activation of mTORC1 is functionally dependent on mTOR kinase activity. Rapamycin, a selective mTORC1 inhibitor, effectively blocked adenine-induced phosphorylation of S6 kinase and 4E-BP1, consistent with its established role in suppressing mTORC1 signaling^36^. Complementing these pharmacological findings, expression of a kinase-dead, dominant-negative mTOR similarly inhibited adenine-stimulated phosphorylation of these downstream targets. Together, these data confirm that adenine enhances mTORC1 signaling and that both pharmacological and genetic inhibition of mTOR effectively attenuate this response.

Semaglutide, a GLP-1 receptor agonist (GLP-1RA), is widely recognized for its metabolic benefits and pleiotropic effects in obesity and diabetes; however, the molecular mechanisms by which it slows the progression of diabetic kidney disease (DKD) remain incompletely defined^37^. In this study, we report that semaglutide directly attenuates adenine-induced Akt–tuberin phosphorylation and downstream mTORC1 activation in human proximal tubular epithelial cells. This novel finding identifies a previously unrecognized mechanism by which GLP-1RAs suppress mTORC1-dependent phosphorylation of S6 kinase and 4E-BP1, key regulators of translational control and cellular growth in tubular epithelial cells. Importantly, semaglutide treatment effectively inhibited adenine-induced Akt–tuberin phosphorylation and subsequent mTORC1 activation, resulting in marked attenuation of both tubular hypertrophy and extracellular matrix (ECM) protein accumulation. These results provide mechanistic evidence that GLP-1RA signaling directly targets the Akt–tuberin–mTORC1 axis in proximal tubular epithelial cells.

We have previously demonstrated that the PI3K–Akt–mTORC1 signaling axis plays a central role in regulating matrix protein expression in renal cells^38^,^39^. To determine whether GLP-1RAs modulate this pathway at an upstream regulatory level, we examined their effects in adenine-treated proximal tubular epithelial cells. Notably, constitutive hyperactivation of PI3K, Akt, or mTORC1 abolished GLP-1RA–mediated suppression of adenine-induced ECM protein expression and cellular hypertrophy.

These findings indicate that GLP-1RAs exert their antifibrotic and antihypertrophic effects by targeting signaling events upstream of PI3K, thereby preventing activation of the Akt–tuberin–mTORC1 cascade. Collectively, this work uncovers a previously unrecognized intracellular mechanism through which GLP-1RAs may attenuate tubular injury and early fibrotic remodeling in DKD.

## Limitations

Our study has several limitations. First, it is primarily based on in vitro experiments using HK-2 proximal tubular epithelial cells and therefore does not fully recapitulate the complex cellular and metabolic milieu of DKD in vivo. Although adenine levels are increased in diabetic kidneys, adenine exposure alone does not reflect the full spectrum of diabetic metabolic stressors. Furthermore, while our data identify PI3K/Akt/mTORC1 as a key pathway mediating GLP-1RA–induced renoprotection, GLP-1RAs may also engage additional signaling pathways, including AMPK, inflammatory, or mitochondrial pathways, which were not examined in this study. Finally, the long-term functional consequences of sustained mTORC1 modulation by GLP-1RAs require validation in vivo.

## Conclusion

Our findings identify adenine-induced activation of the Akt–tuberin–mTORC1 signaling axis as a key driver of proximal tubular hypertrophy and extracellular matrix accumulation. Semaglutide directly suppresses Akt-dependent tuberin phosphorylation and downstream mTORC1 signaling, resulting in attenuation of mTORC1-mediated translational activation, tubular cell growth, and profibrotic matrix production. These data establish a previously unrecognized mechanism by which GLP-1 receptor agonism directly targets the Akt–tuberin–mTORC1 pathway to limit tubular injury and early fibrotic remodeling in diabetic kidney disease.

## Data availability

All data are contained within the article.

## Author contributions

F. D. data curation; F. D. and K.S formal analysis; F.D. K.S. conceptualization; K.S. supervision; K.S. funding acquisition; FD. K.S, S.D writing–original draft; K.S. project administration; K.S, S.D,S.K. writing-review and editing; S.K. formal analysis.

Dr. Sharma is supported by the National Institute of Diabetes and Digestive and Kidney Diseases of the National Institutes of Health (NIH) for a project conducted at the The University of Texas Health Science Center at San Antonio (04/01/2023–03/31/2028) and a Merit Review Award (2I01BX001340-09A1) from the United States Department of Veterans Affairs, through the South Texas Veterans Health Care System, with research conducted at the Audie L. Murphy Memorial Veterans’ Hospital (04/2022–03/2026). The goal of this project is to determine the role of AMP-activated protein kinase (AMPK) subunits in tubular cell injury in diabetic kidney disease. This support is currently active.

## Conflict of interest

The authors do not have any conflicts of interest with the content of the article.

## Notes

### Competing Interest Statement

The authors have declared no competing interest.

## References

1. Kovesdy CP. Epidemiology of chronic kidney disease: an update. Kidney Int Suppl. 2022;12:7–11.

2. Alfego D, et al. Chronic kidney disease testing among at-risk adults in the U.S. remains low: real-world evidence from a national laboratory database. Diabetes Care. 2021;44(9):2025–2032.

3. Erfanpoor S, et al. Diabetes, hypertension, and incidence of chronic kidney disease: is there any multiplicative or additive interaction? Int J Endocrinol Metab. 2020;19(1):e101061.

4. Humphreys BD. Mechanisms of renal fibrosis. Annu Rev Physiol. 2018;80:309–326.

5. Drexler Y, Fornoni A. Adenine crosses the biomarker bridge: from omics to treatment in diabetic kidney disease. J Clin Invest. 2023;133(20):e174015.

6. Sharma K, et al. Endogenous adenine mediates kidney injury in diabetic models and predicts diabetic kidney disease in patients. J Clin Invest. 2023;133(20):e 170341

7. Saliba J, et al. Inhibition of methylthioadenosine phosphorylase protects from experimental acute kidney injury. Am J Physiol Renal Physiol. 2025;329(2):F250–F256.

8. Müller TD, et al. Glucagon-like peptide 1 (GLP-1). Mol Metab. 2019;30:72–130.

9. Marzook A, Tomas A, Jones B. The interplay of glucagon-like peptide-1 receptor trafficking and signalling in pancreatic beta cells. Front Endocrinol (Lausanne). 2021;12:678055.

10. Ibrahim SS, et al. The effect of GLP-1 receptor agonists on the medical triad of obesity, diabetes, and cancer. Cancer Metastasis Rev. 2024;43(4):1297–1314.

11. Andersen A, et al. Glucagon-like peptide 1 in health and disease. Nat Rev Endocrinol. 2018;14(7):390–403.

12. Fang S, et al. Exendin-4 improves diabetic kidney disease in C57BL/6 mice independent of brown adipose tissue activation. J Diabetes Res. 2020;2020:9084567.

13. Das F, et al. PDGF receptor-β uses Akt/mTORC1 signaling node to promote high glucose–induced renal proximal tubular cell collagen I (α2) expression. Am J Physiol Renal Physiol. 2017;313(2):F291–F307

14. Ohno Y, et al. Isolation of hyperactive mutants of mammalian target of rapamycin. J Biol Chem. 2008;283(46):31861–31870.

15. Ghosh Choudhury G. Akt serine threonine kinase regulates platelet-derived growth factor–induced DNA synthesis in glomerular mesangial cells. J Biol Chem. 2001;276(38):35636–35643.

16. Ghosh Choudhury G, et al. c-Src couples PI3 kinase/Akt and MAPK signaling to PDGF-induced DNA synthesis in mesangial cells. Cell Signal. 2006;18:1854–1864.

17. Das F, et al. Unrestrained mammalian target of rapamycin complexes 1 and 2 increase expression of phosphatase and tensin homolog deleted on chromosome 10 to regulate phosphorylation of Akt kinase. J Biol Chem. 2012;287(6):3808–3822.

18. Das F, et al. Tyrosines 740/751 of PDGFRβ contribute to the activation of Akt/HIF-1α/TGF-β nexus to drive high glucose–induced glomerular mesangial cell hypertrophy. Cell Signal. 2018;42:44–53.

19. Das F, et al. Oncoprotein DJ-1 interacts with mTOR complexes to effect HIF-1α–dependent expression of collagen I (α2) during renal fibrosis. J Biol Chem. 2019;294(24):9440–9460.

20. Laplante M, Sabatini DM. mTOR signaling in growth control and disease. Cell. 2012;149(2):274–293.

21. Saxton RA, Sabatini DM. mTOR signaling in growth, metabolism, and disease. Cell. 2017;168:960–976.

22. Li X, et al. DNA-templated organic synthesis and selection of a library of sequence-programmed synthetic small-molecule macrocycles. Trends Biochem Sci. 2004;29(1):32–38.

23. Wullschleger S, Loewith R, Hall MN. TOR signaling in growth and metabolism. Cell. 2006;124(3):471–484.

24. Li R, et al. Glucagon-like peptide-1 receptor agonist improves renal tubular damage in mice with diabetic kidney disease. Diabetes Metab Syndr Obes. 2022;15:1331–1345.

25. Huang L, et al. Liraglutide suppresses production of extracellular matrix in renal tubular cells via inhibition of Wnt/β-catenin signaling. Am J Physiol Renal Physiol. 2020;319(3):F458–F468.

26. Ninčević V, et al. Renoprotective effect of liraglutide is mediated via inhibition of TGF-β1 in an LLC-PK1 cell model of diabetic nephropathy. Curr Issues Mol Biol. 2022;44(3):1087–1114.

27. Nematalla A, et al. Glucagon-like peptide-1 agonists alleviate adenine-induced nephrotoxicity in rats: interaction with the renin–angiotensin system and role of NLRP3 inflammasome, nephrin, and KIM-1. Biochem Pharmacol. 2025;242:117431.

28. Doumani A, et al. GLP-1 receptor agonists and diabetic kidney disease: a game changer in the field? Life (Basel). 2024;14(11):1478.

29. Yu M, et al. GLP-1 receptor agonists in diabetic kidney disease: current evidence and future directions. Kidney Res Clin Pract. 2022;41(2):136–149.

30. Inoki K, et al. TSC2 is phosphorylated and inhibited by Akt and suppresses mTOR signaling. Nat Cell Biol. 2002;4(9):648–657.

31. Manning BD, Cantley LC. AKT/PKB signaling: navigating downstream. Cell. 2007;129(7):1261–1274.

32. Tee AR, et al. Tumour suppressors hamartin and tuberin: intracellular signalling. Curr Biol. 2003;13(15):1259–1268.

33. Ibrahim HN, et al. Diabetic nephropathy. J Am Soc Nephrol. 1997;8:487–493.

34. Falke LL, et al. Diverse origins of the myofibroblast—implications for kidney fibrosis. Nat Rev Nephrol. 2015;11:233–244.

35. Fantus D, et al. Roles of mTOR complexes in the kidney: implications for renal disease and transplantation. Nat Rev Nephrol. 2016;12:587–609.

36. Lamming DW. Inhibition of the mechanistic target of rapamycin (mTOR): rapamycin and beyond. Cold Spring Harb Perspect Med. 2016;6(5):a025924.

37. Kawanami D, Takashi Y. GLP-1 receptor agonists in diabetic kidney disease: from clinical outcomes to mechanisms. Front Pharmacol. 2020;11:967.

38. Dey N, et al. High glucose enhances microRNA-26a to activate mTORC1 for mesangial cell hypertrophy and matrix protein expression. Cell Signal. 2015;27:1276–1285.

39. Dey N, et al. MicroRNA-21 orchestrates high glucose–induced signals to TOR complex 1, resulting in renal cell pathology in diabetes. J Biol Chem. 2011;286:25586–25603.

